# Synergistic mitigation of methane and ammonia emissions from the livestock manure management chain by a synthetic community

**DOI:** 10.64898/2026.12.03.771270

**Authors:** Jun Liu, Jing He, Yanliang Xu, Bo Wu, Yifu Chen, Shuqi Zou, Yutian Wu, Rongfeng Jiang, Mingxiong He, Jinping Dai, Xia Li

## Abstract

Livestock manure management is a prominent source of methane (CH_4_), a potent greenhouse gas, and ammonia (NH_3_), a key precursor to particulate pollution (PM_2.5_) and ecosystem eutrophication. Bio-acidification using lactic acid bacteria synthetic communities (LAB SynCom) has emerged as a promising strategy during manure storage. However, its application is constrained by high carbon source costs, and its combined effects on CH_4_ and NH_3_ emissions across the full manure management chain remain uncharacterized. In this study, we employed sugarcane molasses, an abundant sugar industry byproduct, as a low-cost carbon source to reduce implementation costs. At a 6% addition of molasses, LAB SynCom rapidly acidified pig manure to pH 5.5 within 24 h and maintained stable acidification. Over a 45-day storage period, LAB SynCom acidification (SCA) reduced NH_3_ emissions by 85% and CH_4_ emissions by 91.2%, outperforming conventional sulfuric acid acidification (SAA, 80% NH_3_ and 87.9% CH_4_ reduction). During subsequent composting of acidified manure, NH_3_ emissions remained suppressed in the early phase but rebounded during the thermophilic stage. 16S rRNA gene amplicon sequencing revealed that SCA markedly reduced microbial alpha diversity and the abundance of ammoniacal and methanogenic taxa during storage and early composting. High temperatures during the compost thermophilic phase inhibited LAB activity and restored NH_3_ release. This study provides a comprehensive evaluation of synthetic community-based acidification across the full manure management chain, demonstrating its strong potential as a green strategy for mitigating greenhouse gases and nitrogen pollutants in sustainable livestock waste management.

## 1. Introduction

The management of biowaste, particularly livestock manure, represents a critical frontier for global greenhouse gas (GHG) mitigation and environmental pollution control. Methane (CH_4_), a short-lived climate pollutant with a 100-year global warming potential 28 times that of CO_2_, is primarily generated during anaerobic decomposition of organic waste and contributes substantially to climate change[1, 2]. Meanwhile, ammonia (NH_3_) volatilized from manure drives fine particulate matter (PM_2.5_) formation, terrestrial eutrophication, soil acidification and biodiversity loss, and indirectly alters ecosystem carbon and nitrogen cycles [3–7]. The livestock manure management chain accounts for a large share of anthropogenic NH_3_ and CH_4_ emissions worldwide, making dual mitigation of these gases a priority for sustainable agriculture and climate action [2, 8–11].

Current strategies to mitigate gaseous emissions from livestock manure include physical, biological, and chemical categories, each with distinct trade-offs [9, 12, 13]. Physical measures such as storage covers and feces-urine separation reduce gas release but fail to suppress in situ gas generation and exert limited effects on CH_4_ abatement [12]. Biological approaches, including dietary protein reduction and microbial assimilation [9, 14, 15], generally show moderate mitigation efficiencies. Chemical strategies, particularly manure acidification, suppress methanogenic activities and ammonia volatilization, delivering high abatement efficiencies for both CH_4_ and NH_3_ [12, 16–19]. Among these, sulfuric acid acidification has been widely adopted in the European Union and recommended in Asian regions as a benchmark technology, achieving over 80% reduction of both gases during storage [9, 11, 14, 20]. However, strong mineral acids pose corrosion risks, generate sulfide aerosols harmful to animal and human health, and may degrade soil quality when acidified manure is applied as organic fertilizer [21, 22]. These drawbacks have driven the search for safer, bio-based alternatives for biowaste GHG mitigation.

As an alternative to mineral acids, bio-acidification driven by lactic acid bacteria (LAB) has attracted increasing attention for its mild properties and environmental compatibility [23, 24]. Native LAB bio-acidification, however, suffers from slow acidification kinetics, typically requiring ∼5 days to reach pH 5.5 [23, 24], which allows substantial NH_3_ loss during the initial 8-24 h window when urea hydrolysis peaks [24–27]. To address this gap, a synthetic LAB community (LAB SynCom) with high acid-producing activity was recently developed, achieving over 95% NH_3_ abatement in lab-scale tests [15]. Despite its high efficiency, three critical barriers remain for practical application: (1) reliance on refined carbon sources leads to high operational costs; (2) long-term and pilot-scale mitigation performance, particularly for CH_4_, remains unvalidated; and (3) the cascading effects of acidified manure on subsequent composting and anaerobic digestion stages, including GHG emissions and microbial succession, have not been systematically evaluated across the full waste management chain.

To address these knowledge gaps, this study systematically evaluated LAB SynCom-based bio-acidification across the full pig manure management chain using three core modules (Fig. 1). First, we screened three low-cost agricultural byproducts as carbon sources to identify the optimal substrate for cost-effective acidification. Second, we compared the mitigation performance of LAB SynCom acidification (SCA) and benchmark sulfuric acid acidification (SAA) on NH_3_ and CH_4_ emissions during 45-day pilot-scale storage, coupled with 16S rRNA gene sequencing to reveal microbial mechanisms. Third, we assessed the impacts of acidified manure on subsequent composting and anaerobic digestion processes, in terms of gaseous emissions, physicochemical properties, and microbial community succession. This study provides a comprehensive assessment of SynCom-driven bio-acidification as a green GHG mitigation technology for biowaste management, offering practical insights for sustainable livestock waste systems.

**Fig. 1.**
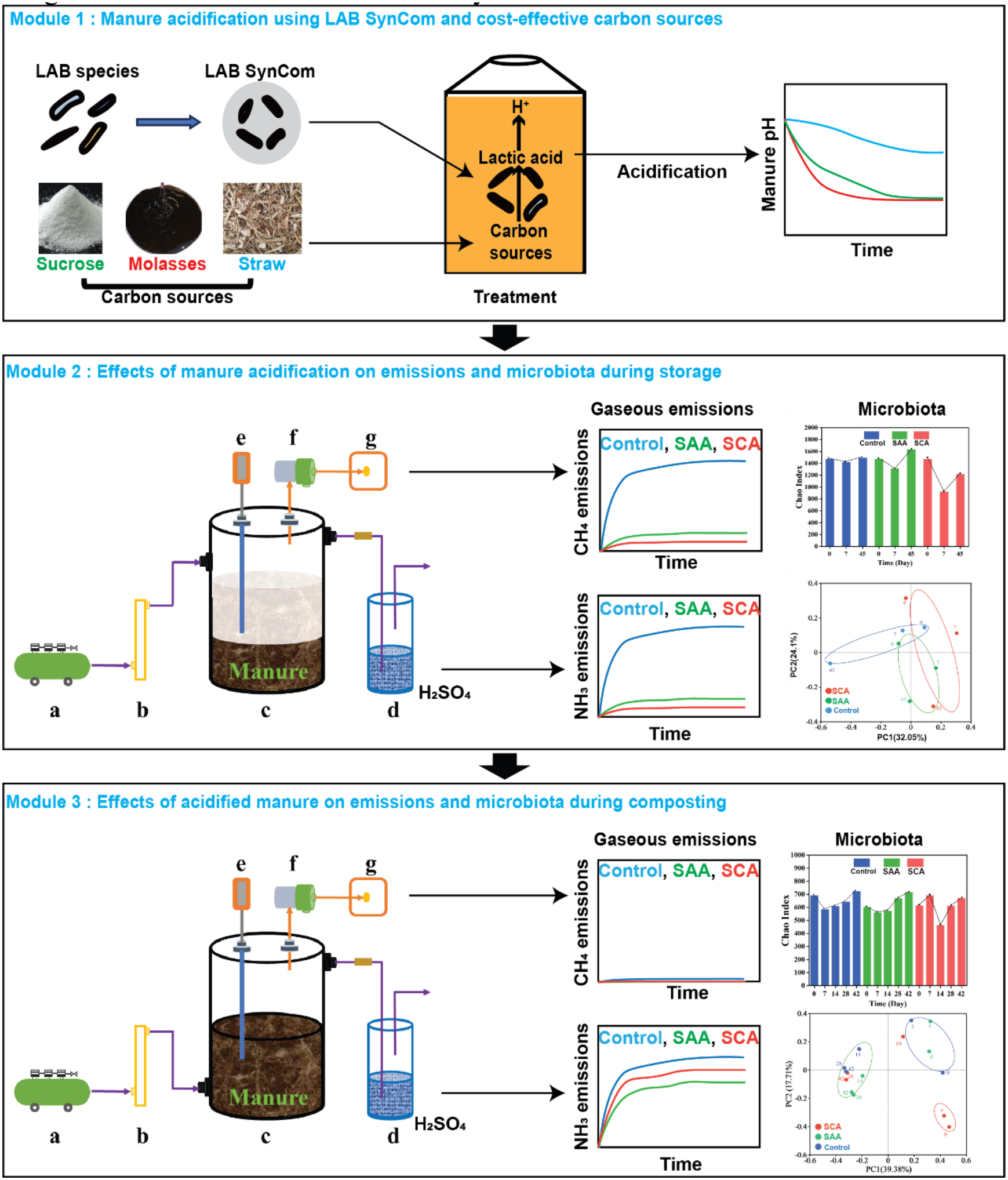
Experimental design for reducing treatment costs and exploring LAB SynCom treatment for mitigation in the manure management chain. Module 1 illustrates the effects of three carbon sources on manure acidification using LAB SynCom. Modules 2 and 3 illustrate the evaluation of LAB SynCom treatment during manure storage and composting, respectively. The experimental setup applied in Modules 2 and 3 includes (a) aerator pump, (b) airflow meter, (c) reactor, (d) impinger containing sulfuric acid solution (0.5%) for absorbing NH_3_ emissions, (e) thermometer, (f) vacuum pump, and (g) Tedlar gas sampling bag for collecting CH_4_ emissions.

## 2. Materials and methods

### 2.1. Materials

#### 2.1.1. Manure sampling

Fresh feces and urine samples from fattening pigs (Yorkshire breed, 90–100 kg, 6 months old) were collected for headspace experiments. The samples were obtained from a cooperative pig farm in Sichuan Province, a major pig farming region and a significant hotspot for NH_3_ emissions [28]. The farm adheres to feeding standards established by a prominent swine company in Chengdu, renowned for its expertise in pig nutrition. Urine and feces were collected separately in clean plastic containers to prevent cross-contamination and stored at −15 °C for later analysis.

Ethics statement: All sampling procedures were conducted in accordance with the animal welfare guidelines of the Biogas Institute of Ministry of Agriculture and Rural Affairs. No invasive operations were performed on the animals during sample collection. The pigs were housed under standard feeding conditions with free access to clean water and a balanced diet composed of corn grain, soybean meal, fish meal, wheat bran, minerals, and vitamins. The physicochemical parameters of feces, urine, and manure are presented in Table 1.

**Table 1.** Physicochemical parameters of feces, urine, and manure.

| Parameters | Unit | Feces | Urine | Manure |
|---|---|---|---|---|
| pH |  | 7 | 7.1 | 7.1 |
| TS | % | 31 | 0 | 17.9 |
| TAN | g/L | 3.87 | 1.15 | 2.41 |

\* TS: total solid, TAN: total ammonia nitrogen

#### 2.1.2. Carbon sources

Sugarcane molasses, a byproduct of the sugar industry, was collected from Laibin in Guangxi Province, a primary sugar-producing region in China. Corn stalks, a substantial byproduct of corn agriculture, were collected from Minqin in Gansu Province, a key region for corn cultivation. After collection, the corn stalks were crushed to an approximate length of 1.5 cm.

#### 2.1.3. LAB SynCom

The synthetic community of lactic acid bacteria (LAB SynCom) was constructed using *Enterococcus durans* HJ1, *Lacticaseibacillus paracasei* HJ2, and *Lactiplantibacillus plantarum* HJ3 as in our previous study [15]. LAB species were cultured in MRS liquid medium at 37 °C and 200 rpm for 16 h, and cells were harvested and washed with distilled water for manure treatment.

### 2.2. Methods

#### 2.2.1. LAB SynCom-based manure acidification using three carbon sources

Fresh pig feces and urine were mixed at a mass-to-volume ratio of 1:3 to prepare manure [15, 25]. 30 mL of manure was added to a 50-mL culturing tube, and 10% LAB SynCom (by manure volume) was added. To investigate the effects of carbon sources on acidification, sucrose (1%, 2%, 4%, 6%, 8%, 10%, 12%, and 14%), molasses (2%, 4%, 6%, 8%, 10%, 12%, 14%, and 16%), and straw (2%, 4%, and 8%) were separately introduced. Control 1, with only LAB SynCom and manure, and control 2, with manure only, were used as control groups. The target pH for the acidification was set at 5.5, and pH was recorded every 24 h for 8 days. The optimal type and amount of carbon source were determined based on the observed pH changes (Fig. 1, Module 1).

#### 2.2.2. Experimental setup and operation

To monitor pH, temperature, and NH_3_ and CH_4_ emissions during the storage and composting stages of pig manure, a pilot headspace setup (Fig. 1, Modules 2 and 3) was constructed based on a previously established experimental protocol. This setup comprised several key components (labeled in Fig. 1): (a) an aerator pump, (b) an airflow meter, (c) a 30-L reactor, (d) an impinger containing 0.5% sulfuric acid solution for NH_3_ absorption, (e) a thermometer, (f) a vacuum pump, and (g) a Tedlar gas sampling bag for CH_4_ analysis.

Every 24 h during the storage phase (Fig. 1, Module 2), the vacuum pump (f) was activated to extract 50 mL of headspace gas from the reactor (c) into the Tedlar gas sampling bag (g) for CH_4_ quantification, with a gas retention time of 30 s to ensure sample representativeness. Subsequently, the aerator pump (a) introduced fresh air into the reactor at a constant flow rate of 2.0 L/min, and headspace gas was channeled through the NH_3_ absorption impinger (d) for 15 min to capture total NH_3_ emissions. Every 24 h during the composting phase (Fig. 1, Module 3), fresh air was introduced at the bottom of the reactor (c) at a flow rate of 4.5 L/min for 20 min every 2 h. This aeration regime was optimized to maintain aerobic conditions and ensure consistent gas-flow dynamics during the storage and composting phases.

#### 2.2.3. Acidification during manure storage

During 45 days of manure storage, three experimental treatments were established: a control group, a sulfuric acid acidification group (SAA), and a SynCom-based acidification group (SCA). First, fresh pig feces and urine were thawed in a 40 °C water bath and mixed at a 1:3 mass-to-volume ratio (feces: urine) to prepare manure [15, 25]. 16 L of manure was introduced into each reactor assigned to the control, SAA, and SCA groups. The storage experiment was conducted as a single-batch pilot-scale trial without biological replicates, with one independent reactor per treatment, given the large reactor volume and high operational complexity of pilot-scale setups. All results from this phase are presented as observed values from the pilot run.

For the SCA group, 1.6 L of synthetic community solution containing approximately 8 × 10^8^ CFU/mL lactic acid bacteria (LAB SynCom), amounting to 10% of manure volume, and sugarcane molasses, equivalent to 6% of manure volume (0.96 kg), were added to the reactor. For the SAA group, 1.6 L of a 5% sulfuric acid solution was added to adjust manure pH to 5.5. In the control group, 1.6 L of sterile water was added to maintain volume consistency across treatments.

Throughout the experiment, the temperature and pH of manure in each reactor were monitored and recorded daily. Additionally, 50 mL gas samples were collected daily from the reactor headspace, and 10 mL of sulfuric acid solution samples were taken from the absorption impinger. 5 mL manure samples from each reactor on days 0, 7, and 45 were collected for 16S rDNA amplicon sequencing analysis. At the end of storage, manure was separated into solid and liquid fractions using a sieve. The solid fraction was subsequently utilized for composting, while the liquid fraction was subjected to anaerobic digestion to evaluate its CH_4_ production potential (Fig. 4a).

#### 2.2.4. Composting of the solid fraction of acidified manure

The solid fraction of manure from the control, SAA, and SCA groups was mixed with corn straw at a 7:2 mass ratio to initiate composting. The compost mixture was adjusted to a moisture content of 60%, a carbon-to-nitrogen (C/N) ratio between 25 and 30, and an initial pH of 7.2 to 8.5, as outlined in a previously established protocol [29]. During composting, fresh air was supplied to the bottom of the composting reactor at a flow rate of 4.5 L/min for 20 minutes every 2 h to ensure adequate aeration. The composting temperature was monitored and recorded daily to track thermal changes. Headspace gas samples (50 mL) were collected from the reactor every 8 h, and 10 mL of sulfuric acid solution was obtained daily from the absorption impingers for analysis. Additionally, compost samples (200 g) were collected on days 7, 14, 28, and 42 to evaluate the progress of the composting process. The composting experiment was conducted as a single-batch pilot trial without biological replicates, consistent with the storage phase design, with one reactor per treatment. Materials for composting using the solid fraction of acidified manure are listed in Table 2.

**Table 2.** Materials for composting using solid fraction of acidified manure.

| Groups | Solid fraction (kg) | Corn straw (kg) | Water content (%) | C/N |
|---|---|---|---|---|
| Control group | 4.5 | 1.22 | 59 | 25.5 |
| SAA | 4.7 | 1.14 | 61 | 28 |
| SCA | 4.6 | 1.24 | 58 | 25 |

\* Control group: untreated manure, SAA: sulfuric acid acidification, SCA: LAB SynCom acidification.

#### 2.2.5. Anaerobic digestion of the liquid fraction of acidified manure

A separate batch anaerobic digestion assay was conducted to estimate the recoverable methane potential of the liquid fraction following storage; the resulting methane yield represents potential energy recovery rather than an emission from the manure management chain. 76 mL of liquid fraction from acidified manure from the control, SAA, and SCA groups was added to a 120-mL anaerobic vial, and 4 mL of inoculum containing methanogens (5% of the volume of liquid manure) was added. Vials containing 76 mL of sterile water and 4 mL of methanogens were set as the blank control group (K). N_2_ was used to remove oxygen from the headspace of the anaerobic vial. The vials were cultured at 37 °C. Every two days, a syringe was used to aspirate 0.2 mL of headspace air to measure CH_4_ concentration.

#### 2.2.6. Determination of NH_3_ and CH_4_ emissions

NH_3_ emissions were measured using the Nessler’s reagent method to test the NH_3_ content of air [15, 30]. CH_4_ concentration (Agilent GC 7820A) was determined using high-performance gas chromatography [31].

#### 2.2.7. DNA extraction and 16S rDNA amplicon sequencing

Microbial genomic DNA was extracted from manure storage and compost samples using the E.Z.N.A.® Soil DNA Kit (Omega Bio-tek, USA) following the manufacturer’s instructions. DNA concentration and purity were determined with a NanoDrop 2000 spectrophotometer, and integrity was verified via 1% agarose gel electrophoresis. The V3–V4 hypervariable region of the bacterial 16S rRNA gene was amplified using the primer pair 338F (5’-ACTCCTACGGGAGGCAGCAG-3’) and 806R (5’-GGACTACHVGGGTWTCTAAT-3’). PCR amplicons were purified and used to construct paired-end libraries, which were sequenced on the Illumina NovaSeq 6000 platform (Majorbio Bio-Pharm Technology Co., Ltd., Shanghai, China).

Raw sequencing reads were quality-filtered with fastp, merged with FLASH, and clustered into operational taxonomic units (OTUs) at a 97% sequence similarity threshold using UPARSE v7.1. Chloroplast sequences were removed prior to downstream analysis. Taxonomic classification was assigned using the RDP Classifier against the Silva (SSU123) 16S rRNA database with a confidence threshold of 70%. Sequence data were rarefied to the minimum sample depth to standardize sampling effort, and all bioinformatic analyses were performed on the Majorbio Cloud Platform.

#### 2.2.8. Ecological analysis

Alpha diversity was quantified using the Chao1 index, computed with mothur (version 1.30.2) [32]. Beta diversity was evaluated using Bray-Curtis dissimilarity matrices [33, 34]. Principal coordinate analysis (PCoA) was used to explore sample relationships, and the results were visualized in R (version 3.3.1) using the vegan package (version 2.5-3). Redundancy analysis (RDA) or canonical correspondence analysis (CCA) [35] was applied to examine correlations between environmental variables and microbial community structure using the vegan package (v2.5-3). All analyses were performed on the Majorbio Cloud Platform [36].

#### 2.2.9. Statistical analysis

Total ammonia mitigation efficiency was calculated using Equation (1): Total ammonia mitigation efficiency (%) = (*A*_c_ − *A*_t_)/*A*_c_ × 100% (1) where *A_c_* is the cumulated NH_3_ emissions of the control group (mg) and *A_t_* is the cumulated NH_3_ emissions of the treated group (mg).

Total methane mitigation efficiency was calculated using Equation (2): Total methane mitigation efficiency (%) = (*M*_c_ − *M*_t_)/*M*_c_ × 100% (2) where *M_c_* is the cumulated CH_4_ emissions of the control group (mg) and *M_t_* is the cumulated CH_4_ emissions of the treated group (mg).

## 3. Results and discussion

### 3.1. Effects of carbon sources on acidification by SynCom

Lactic acid bacteria (LAB) are characterized by fermenting carbon sources, particularly sugars, into lactic acid [37, 38]. The availability and type of carbon sources in the environment strongly influence LAB growth and metabolic pathways [39, 40]. In this study, we evaluated three common sugar-rich substrates, sucrose, molasses, and straw, for their potential as substrates for LAB SynCom (Fig. 1, Module 1).

Sucrose reduced manure pH to 5.5 within one day when added at concentrations ≥ 4%. The pH remained stable at low levels throughout the experiment (Fig. 2a). At concentrations ≤ 2%, although pH dropped to 5.5 within the first day, it began to rise after four days and exceeded pH 7 by day 8. These results demonstrate that a 4% sucrose addition effectively achieved and maintained stable acidification, whereas lower concentrations are inadequate for sustaining reduced pH levels.

**Fig. 2.**
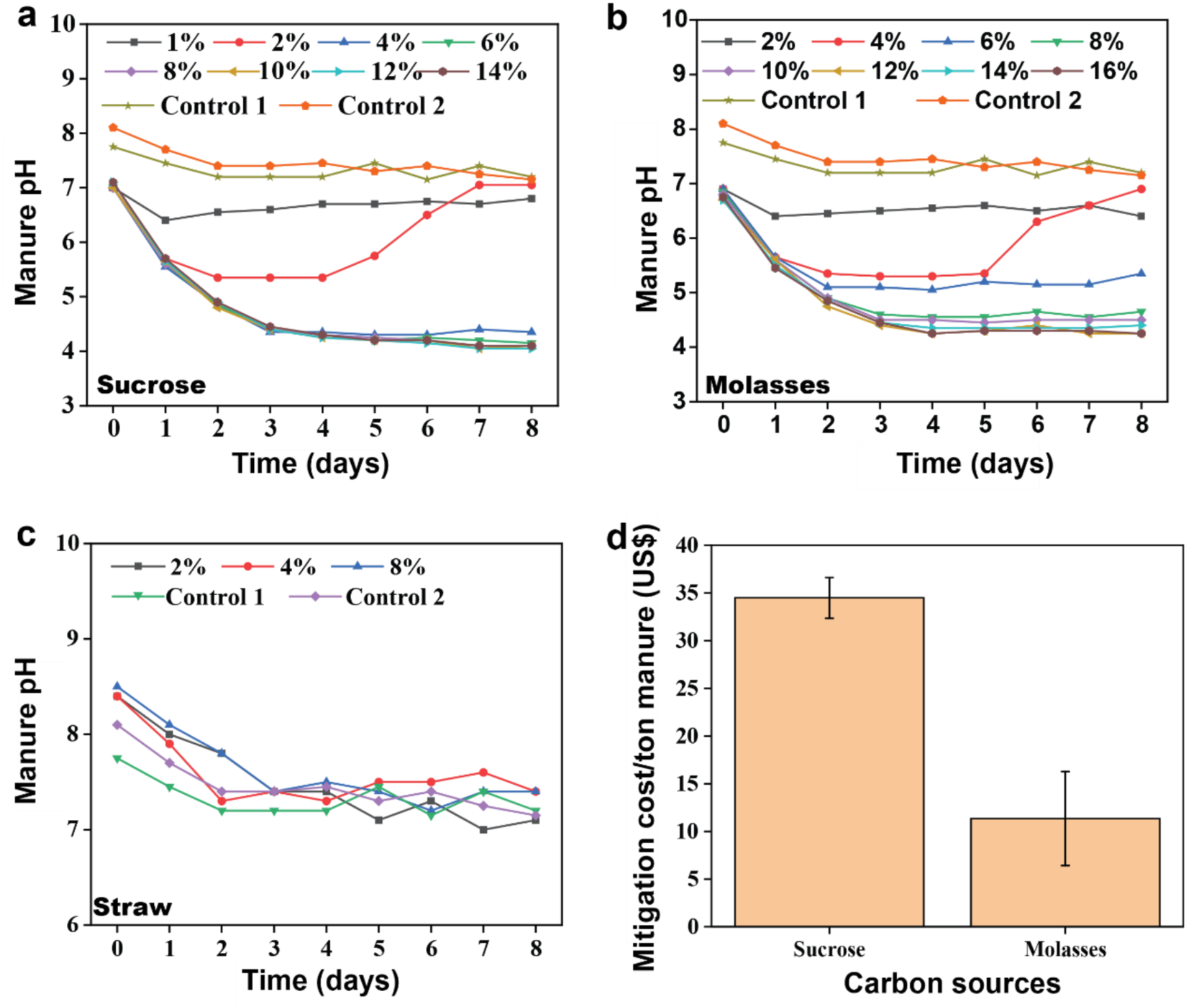
Effects of carbon sources on manure acidification by the LAB SynCom. Dynamics of manure pH during LAB SynCom acidification using (a) sucrose, (b) molasses, (c) straw. (d) The cost evaluation of sucrose and molasses. Control 1, with LAB SynCom and manure only, and control2, with manure only, were set as control groups.

Molasses also displayed a dose-dependent acidification effect. At addition levels ≥ 6%, molasses reduced the pH of manure to 5.5 within one day, further decreasing to pH 5.1 by day 4, where it remained stable thereafter (Fig. 2b). In contrast, a 4% molasses addition reduced the pH to 5.5 within one day, maintaining this level for five days before increasing, ultimately exceeding pH 7 by day 8. At concentrations < 2%, molasses had minimal impact, with pH levels remaining above 6.5. These results suggest that a 6% molasses addition was optimal for effective and sustained acidification, while lower concentrations were insufficient.

Despite a slight decrease in manure pH, straw, even at high concentrations, failed to acidify manure pH to 5.5, with pH remaining above 7 during the treatment (Fig. 2c). This limitation is probably attributable to straw’s high lignocellulose content, which is poorly digestible by LAB [41]. Thus, raw straw was unsuitable for manure acidification via LAB SynCom.

In 2026, sucrose costs range from 824 to 900 US$/ton, while molasses is priced at 131 to 247 US$/ton in mainland China (ChemicalBook, 2026). To acidify one ton of pig manure, 40 kg of sucrose (4%) or 60 kg of molasses (6%) is required, resulting in respective costs of 32.96 to 36.0 US$ for sucrose and 7.86 to 14.82 US$ for molasses (Fig. 2d). Consequently, molasses at a 6% addition rate was as a more cost-effective carbon source for manure acidification using LAB SynCom, with cost reduction by 55.0-78.2% compared with sucrose.

### 3.2. Effect of acidification on NH_3_ and CH_4_ emissions during manure storage

#### 3.2.1. The dynamics of manure temperature and pH

Next, we explored the performance of LAB SynCom using molasses over a 45-day long-term manure storage period. During the storage, temperatures in the SCA, SAA, and control group were influenced by the environmental temperature, fluctuating between 19°C and 35°C (Fig. 3a). In the control group, manure pH rapidly increased to a peak of 9 on the third day, after which it gradually declined, reaching its lowest value of 7.5 by the end of the storage period (Fig. 3b). In contrast, in the SCA group, manure pH rapidly decreased to 5.5 within the first day and then slowly increased to 6.3 by the end of storage. A similar pH trend was observed in the SAA group starting from day 1 (Fig. 3b). These results indicate that the acidification strategy using LAB SynCom effectively and rapidly reduced manure pH, achieving results comparable to those obtained with sulfuric acid treatment over the 45-day storage period.

**Fig. 3.**
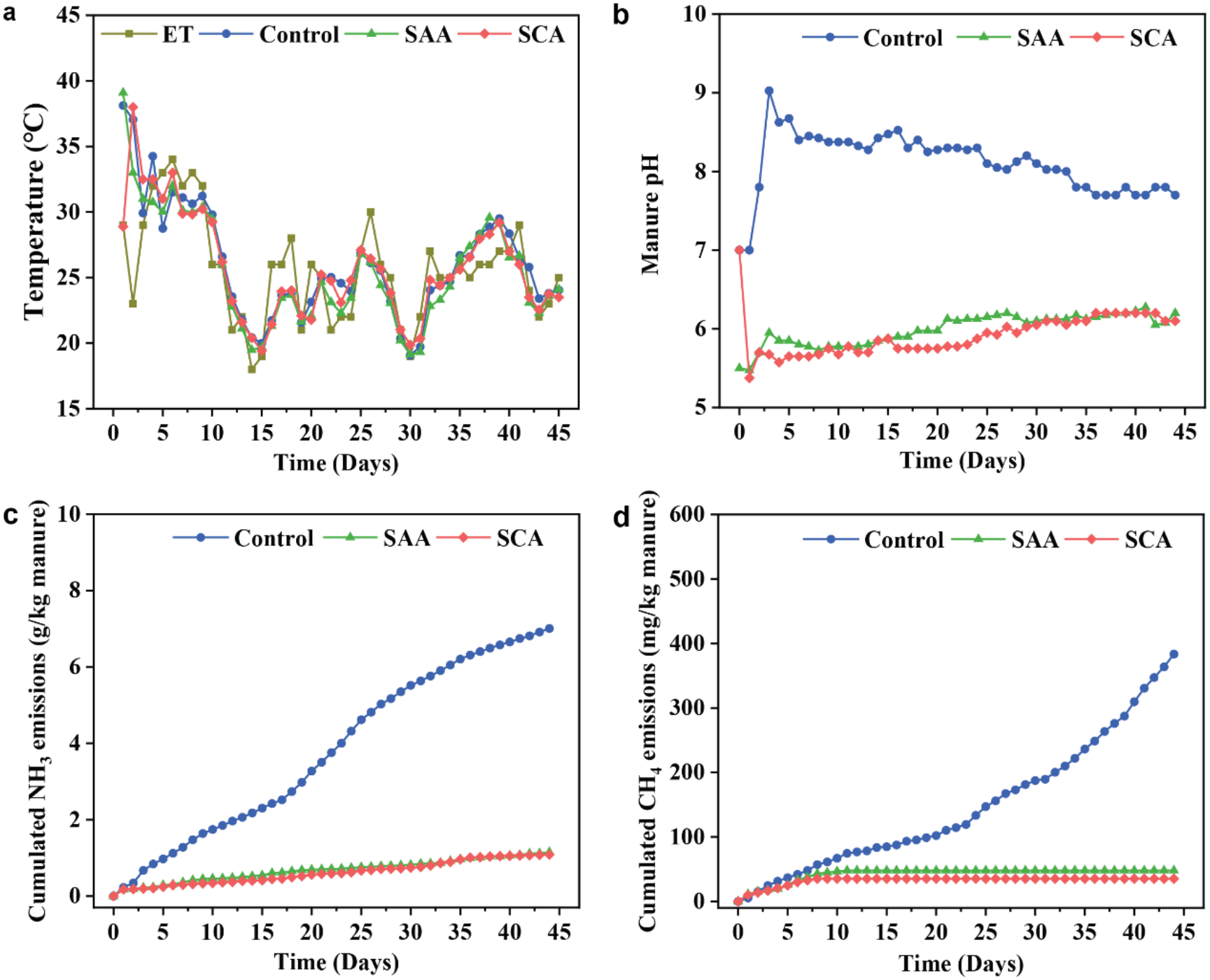
Effects of acidification on the physicochemical index and gaseous emissions during manure storage. (a) temperature of three groups (control, SAA, and SCA) and environmental temperature (ET), (b) pH, (c) cumulated NH_3_ emissions, and (d) cumulated CH_4_ emissions. Control: untreated manure was set as control group; SAA: sulfuric acid acidification; SCA: synthetic community acidification.

#### 3.2.2. Mitigation of NH_3_ emissions by acidification

During manure storage, the cumulated NH_3_ emissions in the control, SAA, and SCA groups were 7.25 g/kg, 1.45 g/kg, and 1.09 g/kg of manure, respectively (Fig. 3c). The mitigation efficiencies of NH_3_ emissions in the SAA and SCA groups were 80% and 85%, respectively. This indicates that acidification by LAB SynCom and sulfuric acid achieved high NH_3_ emission mitigation efficiency. Low pH promotes the conversion of volatile NH_3_ to NH_4_⁺, a non-volatile ionic form that remains in manure [17]. The LAB SynCom significantly inhibits the growth of ureolytic bacteria and urea hydrolysis [15]. These findings might explain the mitigation of NH_3_ by LAB SynCom in this study.

#### 3.2.3. Mitigation of CH_4_ emissions by acidification

During manure storage, the cumulated CH_4_ emissions in the control group reached 399.1 mg/kg manure (Fig. 3d). Emissions were considerably mitigated in the SAA (48.1 mg/kg manure) and SCA group (35.3 mg/kg manure), reaching a mitigation efficiency of 87.9% and 91.2%, respectively. CH_4_ production during storage may be due to enhanced activity of CH_4_-producing bacteria in the anaerobic environment formed [42–44]. However, the low initial pH of acidified manure considerably suppresses the metabolic activity of CH_4_-producing bacteria [45]. Additionally, the low pH increases the solubility of NH_4_^+^ and enhances its toxicity on CH_4_-producing bacteria [46–49].

### 3.3. Effects of acidified manure on the composting process

#### 3.3.1. Dynamics of manure temperature and pH

Temperature is an important indicator of decomposition during the composting process [29, 50, 51]. In the control and SAA groups, the composting process rapidly entered the thermophilic phase (temperature > 50°C) on days 2 and 3, respectively (Fig. 4b). This phase lasted for five days in both groups, with peak temperatures reaching 54°C in the control group and 58°C in the SAA group. In contrast, the SCA group exhibited a longer initial mesophilic phase, lasting until day 6. The composting temperature reached 50°C on day 7 and peaked at 58°C, with a five-day thermophilic phase. After day 16, the temperature in all groups declined and began to fluctuate with the environmental temperature (25°C to 35°C).

**Fig. 4.**
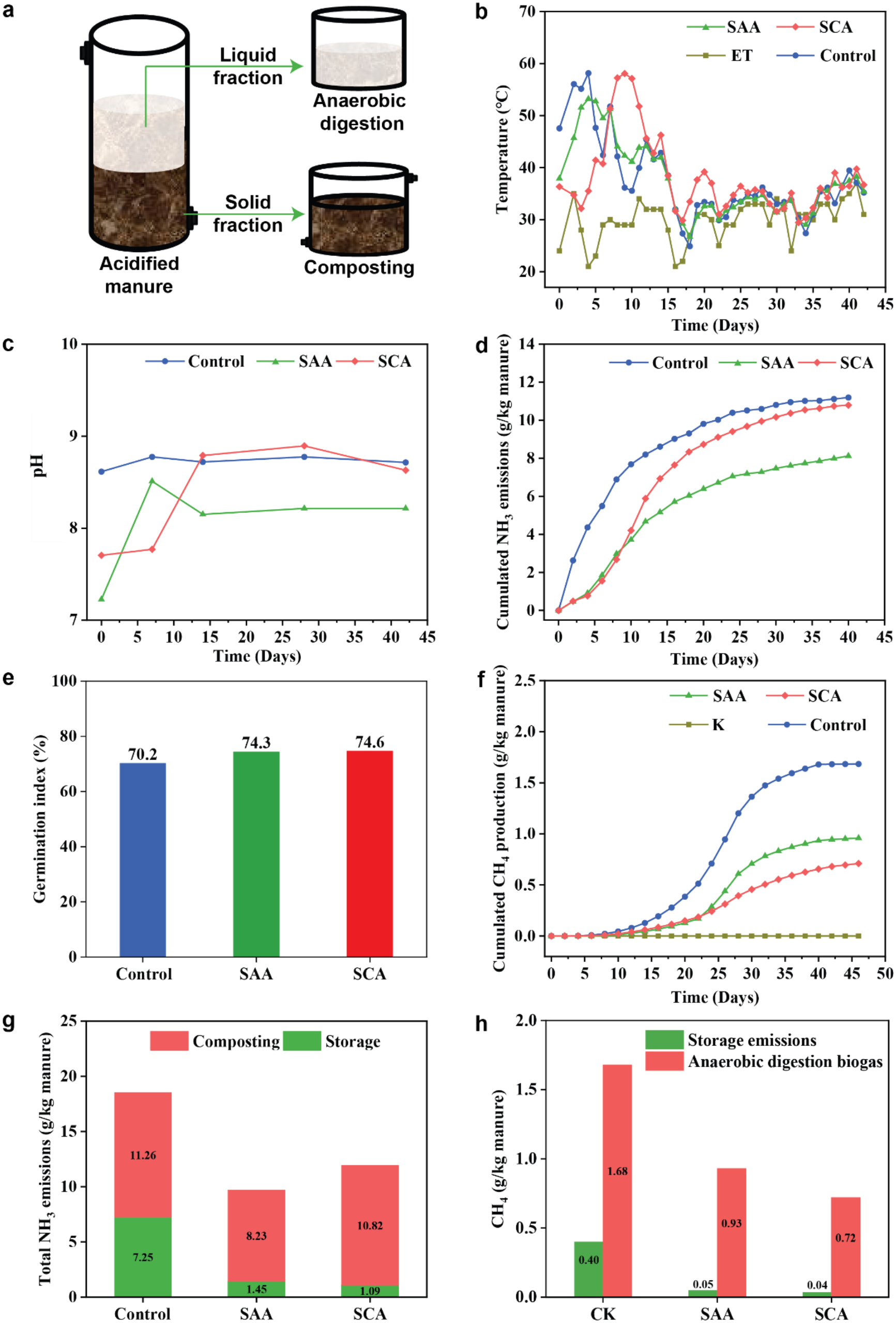
Effects of acidified manure on the physicochemical index and gaseous emissions in the composting process and CH_4_ production in anaerobic digestion. (a) Illustration of composting using the solid fraction and anaerobic digestion using the liquid fraction of acidified manure, (b) temperature, (c) pH, (d) germination index of composting products, (e) cumulated NH_3_ emissions during the composting process, (f) CH_4_ (biogas) production during the anaerobic digestion, and the group with sterile water and methanogens was set as the blank control group (K), (g) evaluation of NH_3_ emissions during the entire manure management chain, (h) CH_4_ emissions during manure storage and biogas production during anaerobic digestion. Control: untreated manure was set as the control group; SAA: sulfuric acid acidification; SCA: synthetic community acidification.

The pH of the control group remained relatively stable at approximately 8.5 (Fig. 4c). In contrast, the initial pH in both the SAA and SCA groups was lower, starting at 7.2 and 7.7. In the SAA group, the pH increased rapidly to 8.5 by day 7 and then slightly decreased to 8.2. In the SCA group, pH remained stable until day 7, then increased sharply to 8.9 and slightly decreased to 8.6 at the end of the composting period. The observed pH increase during composting is probably due to increased NH_3_ concentration and reduced organic acids [52, 53]. After composting, the germination index of compost in all groups was more than 70% (Fig. 4d), indicating composting maturity [54].

#### 3.3.2. Effects of acidified manure on NH_3_ emissions during the composting process

Overall, in all groups, NH_3_ was mainly emitted during the thermophilic phase of composting (Fig. 4e). This observation is consistent with previous studies [52, 55]. In the control group, NH_3_ emissions increased rapidly during the early stage of composting, from day 0 to day 10. In the SAA and SCA groups, NH_3_ emissions exhibited a short lag phase from day 0 to day 5, followed by a rapid increase from day 5 to day 15 in the SAA group and from day 5 to day 20 in the SCA group. Subsequently, NH_3_ emissions increased gradually, reaching cumulated values of 11.26 g/kg, 8.23 g/kg, and 10.82 g/kg manure in the control, SAA, and SCA groups, respectively. The mitigation efficiencies for NH_3_ emissions were 26.9% for the SAA group and 3.9% for the SCA group.

The limited NH_3_ mitigation during the thermophilic phase highlights the need for combined control strategies in practical applications. For instance, biochar amendment at the initial composting stage can adsorb ammonium ions and reduce volatilization, while covered composting with tail gas biofiltration can further capture NH_3_ released during high-temperature periods, achieving synergistic emission reduction across the full composting process.

#### 3.3.3. Effects of acidified manure on CH_4_ production during the composting process and anaerobic digestion

During composting, CH_4_ emissions were negligible in the control, SAA, and SCA groups. This may be due to adequate oxygen supply during composting, which suppresses methanogen growth and metabolism [56, 57].

The anaerobic digestion assay was evaluated separately as recoverable methane potential rather than as a fugitive emission from the manure management chain. During the anaerobic digestion phase, CH_4_ production commenced on day 6 across all groups and reached yields of 1.68 g/kg, 0.93 g/kg, and 0.72 g/kg manure in the control, SAA, and SCA groups, respectively (Fig. 4f). These results indicate that CH_4_ production was notably reduced in the SAA and SCA groups during anaerobic digestion. The reduction of CH_4_ production in the SAA and SCA groups can be attributed to two primary factors: NH_3_ toxicity and low pH following acidification [58]. Regarding NH_3_ toxicity, NH_4_⁺ accumulates substantially during manure storage, reaching levels up to twice that of untreated manure due to the high concentrations of H⁺ supplied by sulfuric acid [17] and lactate [15]. The high content of NH_3_ and NH_4_⁺ shows toxic effects on methanogen activities [46–49]. Additionally, the reduced pH during acidification may inhibit the activity of methanogenic microorganisms. For instance, the activity of *Methanosarcina* species can be inhibited under lower pH conditions [45]. Acidification to a pH range of 5.0-6.0 notably inhibits methanogenic activity, including that of manure-dominant indigenous methanogens [16]. Moreover, bacterial orders such as *Rhodobacterales*, *Pirellulales*, and *Sphaerochaetales* show decreased abundance when pH drops below 5 [59]. These studies indicate the multifaceted inhibitory effects of acidification on CH_4_ production during anaerobic digestion. From a full-chain greenhouse gas management perspective, the CH_4_ emission reduction achieved during the storage phase far outweighs the CH_4_ yield loss during subsequent anaerobic digestion, making the SCA strategy a net emission reduction technology overall. For production scenarios that prioritize biogas energy recovery, reduced methanogenic performance can be mitigated by adjusting the pH of the liquid fraction before anaerobic digestion or increasing the inoculum-to-substrate ratio.

#### 3.3.4. Evaluation of NH_3_ and CH_4_ emissions in the manure management chain under the acidification treatment

To better understand NH_3_ and CH_4_ emission mitigation across the manure management chain, we evaluated total measured emissions from manure storage and composting in each group. The total NH_3_ emissions were 18.51 g/kg, 9.68 g/kg, and 11.91 g/kg manure in the control, SAA, and SCA groups, respectively (Fig. 4g). The NH_3_ emission mitigation efficiencies across the manure management chain were 47.7% in the SAA group and 35.65% in the SCA group. CH_4_ emission totals were calculated using storage measurements only (Fig. 4h). Composting emissions were negligible, and the separately measured anaerobic digestion methane yields were excluded because they represent recoverable energy potential rather than emissions. Mitigation efficiencies of SAA and SCA were 87.9% and 91.2%, respectively. These results demonstrate the effectiveness of both sulfuric acid and LAB SynCom acidification strategies in reducing NH3 and CH4 emissions.

To further quantify the climate benefits of the acidification strategies, we converted CH_4_ emissions into carbon dioxide equivalent (CO_2_e) using the 100-year global warming potential (GWP) factor of 28 from the IPCC Sixth Assessment Report (AR6). During the storage phase, cumulated CH_4_ emissions in the control group corresponded to 11.17 g CO_2_e per kg of manure. The SAA and SCA treatments achieved greenhouse gas reductions of 9.83 g CO_2_e/kg (87.9% reduction) and 10.11 g CO_2_e/kg (91.2% reduction), respectively. Since CH_4_ emissions during composting were negligible across all treatments, the full-chain CH_4_-related greenhouse gas mitigation was almost entirely attributed to the storage stage. In addition, retained ammonium nitrogen in acidified manure can substitute for synthetic fertilizer in agricultural applications, delivering indirect carbon emission benefits. This co-benefit was not included in the current accounting due to limited life cycle inventory data and can be systematically evaluated in future full carbon footprint studies. In practical terms, treating one ton of pig manure with the SCA strategy can avoid approximately 10 kg of CO_2_-equivalent greenhouse gas emissions, delivering measurable climate benefits.

### 3.4. Effect of acidification on manure microbial community

#### 3.4.1. Manure microbial community diversity during storage

Next, we employed 16S rDNA amplicon sequencing to explore the effects of SCA and SAA on manure microbial community composition during storage. At day 0, no obvious differences in the Chao1 index, reflecting the alpha diversity, were observed among the control, SCA, and SAA groups. The Chao1 index of the SCA group decreased considerably at day 7, while that of the other two groups decreased only slightly (Fig. 5a). This is consistent with previous reports of decreased alpha diversity during acidification by LAB SynCom [15]. Furthermore, PCoA revealed that samples from the control, SCA, and SAA groups were relatively clustered at day 0 (Fig. 5b). Over time, samples from the SCA and SAA groups gradually diverged from those of the control group, indicating that both acidification strategies notably reshaped the microbial community structure.

**Fig. 5.**
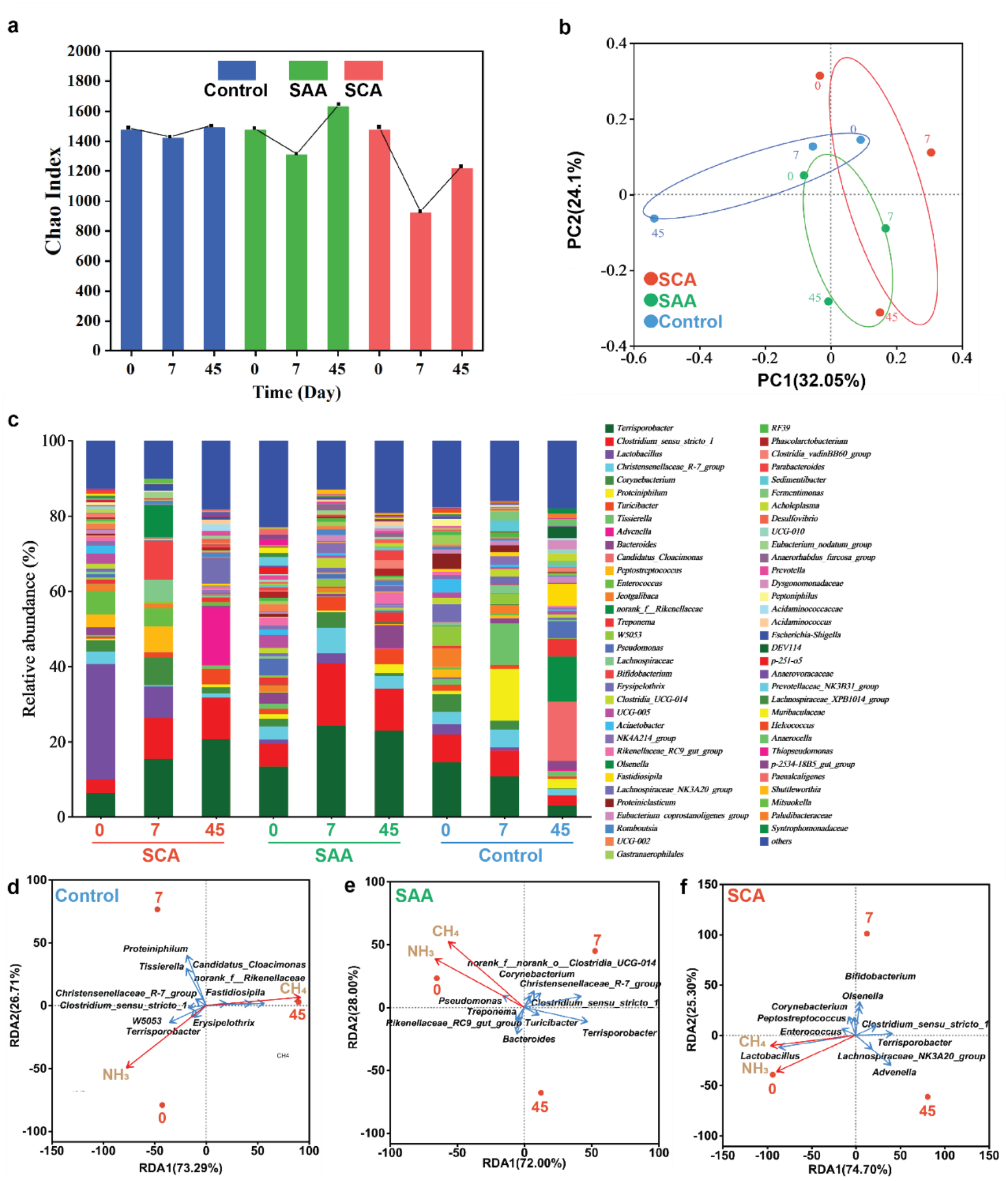
Effects of acidification on the manure microbial community during storage. (a) Chao1 index, (b) PCoA of samples, (c) microbial community composition, and correlation between emissions and microbial genera based on RDA of the (d) Control, (e) SAA, and (f) SCA groups. Control: untreated manure was set as the control group; SAA: sulfuric acid acidification; SCA: synthetic community acidification.

We next explored the influence of SAA and SCA acidification on manure microbial community composition during storage. In the control group, the predominant genera included *Terrisporobacter*, *Clostridium sensu stricto* 1, *Christensenellaceae R-*7 group, *Corynebacterium*, *Proteiniphilum*, *Turicibacter*, *Tissierella*, *Advenella*, and *Candidatus Cloacimonas*, exceeding 1% relative abundance (Fig. 5c). Similarly, in the SAA group, *Terrisporobacter*, *Clostridium sensu stricto* 1, and *Christensenellaceae* R-7 *group* were dominant genera, with maximum relative abundances above 1%. In contrast, in the SCA group, *Lactobacillus* and *Enterococcus* became predominant, reaching a maximum relative abundance of 40% (Fig. 5c). Over time, the relative abundance of *Lactobacillus* and *Enterococcus* decreased substantially, indicating that the LAB SynCom primarily contributed to acidification at the early stage of storage.

Redundancy analysis (RDA) was employed to explore the relationship between microbial taxa and gaseous emissions during manure storage. In the control group, *Terrisporobacter*, *Clostridium sensu stricto* 1, *Christensenellaceae* R-7 group, *Erysipelothrix*, and *W5053* were associated with NH_3_ emissions at the early storage. At the same time, *Candidatus Cloacimonas*, *Fastidiosipila*, and *Rikenellaceae* were linked to CH_4_ emissions in the later storage (Fig. 5d). By contrast, these taxa did not significantly contribute to NH_3_ or CH_4_ emissions in the SAA (Fig. 5e) and SCA (Fig. 5f) groups, probably due to their lower relative abundances. These results suggest that acidification effectively suppressed the activities of NH_3_ - and CH_4_-producing microorganisms in the manure microbiota. Previous studies have shown that acidification by LAB SynCom significantly inhibits the growth of ureolytic bacteria and urea hydrolysis [15]. This reduces urea decomposition efficiency and thus reduces NH_3_ emissions from manure [15]. CH_4_ mitigation through manure acidification is probably due to the inhibition of methanogen activity under low-pH conditions [60, 61]. Specifically, acidification has been demonstrated to significantly reduce *mcrA* transcript abundance, which is critical for methanogenesis [60]. These results indicate that acidification strategies can mitigate gaseous emissions by altering microbial composition and metabolic activity during manure storage.

#### 3.4.2. Manure microbial community composition during the composting process

We further investigated the effects of acidified manure on the microbial community during composting. In the control and SAA group, the Chao1 index decreased during the first seven days but gradually increased after day 7 (Fig. 6a). The thermophilic phase probably inhibited the growth of heat-sensitive microorganisms, consistent with previous findings [50, 62]. In contrast, the SCA group exhibited an initial increase in the Chao1 index from day 0 to day 7, followed by a decrease. This trend might be attributed to the low pH reducing the abundance of cellulose- and lignin-degrading microorganisms [63–65]. At the onset of composting, straw likely promoted the growth of these microorganisms, facilitating composting progression, as indicated by the subsequent thermophilic phase and declining Chao1 index (Fig. 6a). Following the thermophilic phase, the Chao1 index in all three groups increased until the end of composting. Moreover, PCoA showed that samples from the control and SAA group were clustered at day 0 and 7 but were distinct from the SCA group during the same period (Fig. 6b). Notably, by day 14, the SCA group samples became more similar to the control and SAA group samples from day 7. By the end of composting, samples from all three groups were clustered together. These shifts in alpha and beta diversity suggest a recovery pattern in the microbial community after SCA treatment during composting.

**Fig. 6.**
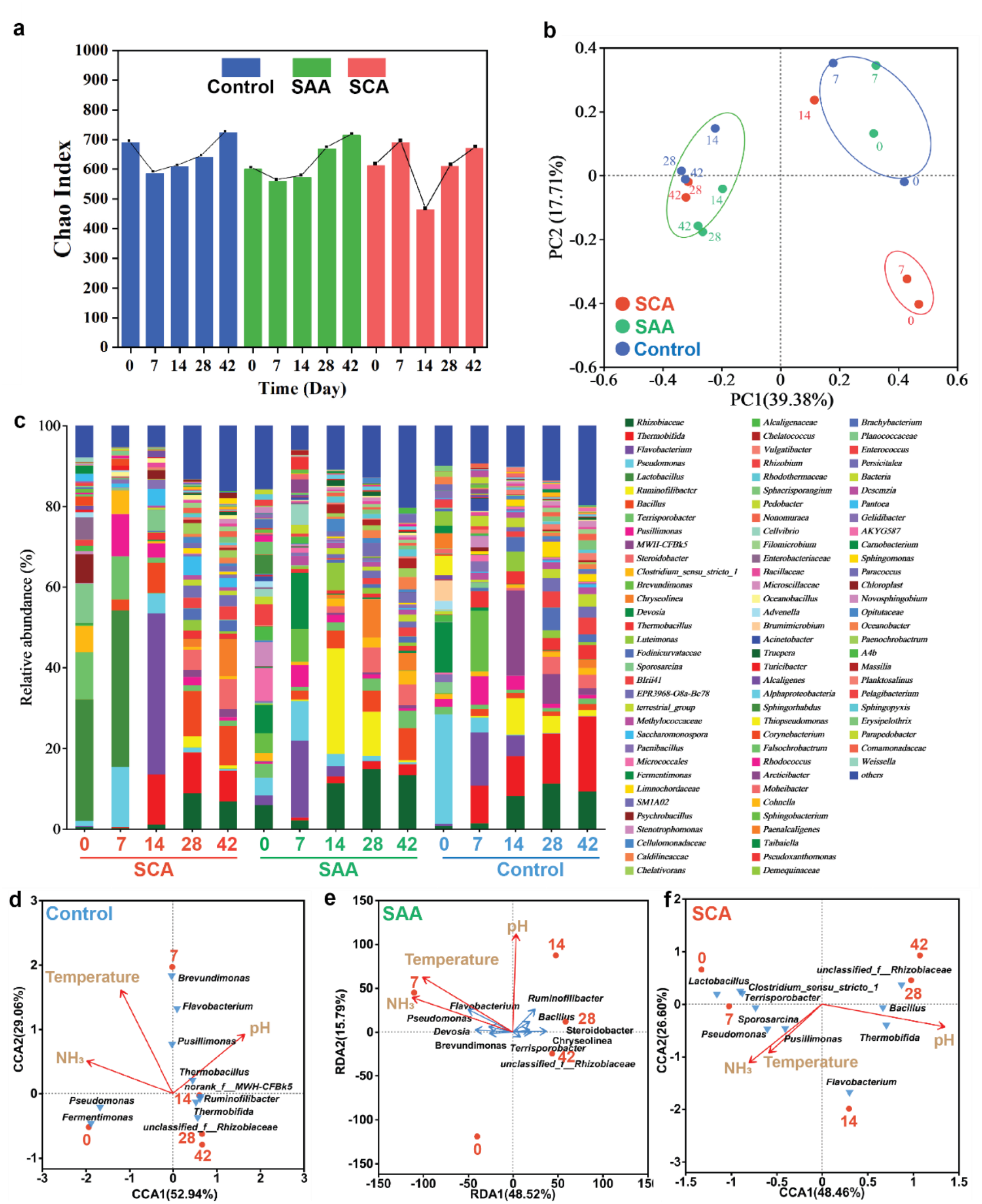
Effects of acidified manure on the microbial community during composting. (a) Chao1 index, (b) PCoA of samples, (c) microbial community composition, and correlation between emissions and microbial genera based on RDA/CCA of the (d) Control, (e) SAA, and (f) SCA groups. Control: untreated manure was set as the control group; SAA: sulfuric acid acidification; SCA: Synthetic Community acidification.

We next explored how acidified manure influenced microbial community components during composting. During the temperature-elevating phase (day 0 to day 7) in the control and SAA groups, the dominant genera included *Pseudomonas*, *Flavobacterium*, *Thermobifida*, *Bacillus*, and *Brevundimonas* (Fig. 6c). Among these, *Bacillus*, *Flavobacterium*, *Thermobifida*, and *Brevundimonas* are known to degrade cellulose and lignin [29, 66, 67]. After day 7, the dominant genera shifted to *Rhizobiaceae*, *Ruminofilibacter*, and *Thermobifida*. In the SCA group, *Lactobacillus* from the solid fraction of acidified manure was the predominant genus at the beginning of composting, comprising approximately 30% relative abundance at day 0, increasing to 40% by day 7. *Lactobacillus* can metabolize soluble carbon sources such as cellobiose and xylose [15], which may explain its increase and the stable pH observed during the early composting phase. At the same time, *Lactobacillus* dominance may also have delayed the temperature increase. After day 7, *Pseudomonas*, *Flavobacterium*, *Thermobifida*, and *Bacillus* became dominant, while *Lactobacillus* declined notably. These four genera effectively utilize cellulose and lignin from straw, generating bioheat and driving the composting process, which contributed to *Lactobacillus*’s decline.

During composting in the control group, CCA and RDA identified temperature as a key factor influencing NH_3_ emissions during the thermophilic phase across all groups, consistent with previous studies [52, 55]. In the control group, *Pseudomonas*, *Fermentimonas*, *Flavobacterium*, *Brevundimonas*, and *Pusillimonas* were associated with NH_3_ and temperature from day 0 to day 7 (Fig. 6d). Similarly, in the SAA group, *Pseudomonas*, *Flavobacterium*, *Brevundimonas*, and *Devosia* were linked to NH_3_ and temperature during the same period (Fig. 6e). In the SCA group, *Pseudomonas*, *Pusillimonas*, *Sporosarcina*, and *Flavobacterium* were associated with NH_3_ and temperature from day 7 to day 14 (Fig. 6f). Several microbiological and physicochemical factors likely contributed to the elevated NH_3_ emissions observed during the thermophilic phase. Microbiologically, active microbial metabolism generates bioheat, increasing ambient temperature [29, 68]. The elevated temperatures accelerate the decomposition of organic nitrogen sources, such as proteins, peptides, amino acids, and urea, thereby generating NH_3_ [55, 69, 70]. Physiochemically, high temperature enhances water evaporation and increases the concentration of NH₄⁺, promoting its conversion to NH_3_ [53]. These results indicate that the mutual interactions between microbes and physicochemical factors jointly contribute to ammonia emissions during composting.

## Conclusion

The findings of this study demonstrate that bio-acidification by LAB SynCom coupled with a low-cost agricultural byproduct carbon source effectively mitigates NH_3_ and CH_4_ emissions throughout the livestock manure management chain, with a particularly pronounced mitigation effect during the storage phase. LAB SynCom treatment significantly reduces the abundance of microorganisms involved in NH_3_ release and CH_4_ generation during manure storage and the early stage of composting, which underpins the observed gas abatement performance. However, the NH_3_ mitigation effect of LAB SynCom is largely diminished during the thermophilic phase of composting due to high-temperature inhibition of LAB activity. Overall, bio-acidification by LAB SynCom shows strong potential for synergistic control of greenhouse gases and nitrogen pollutants in manure management systems. It provides a low-cost, environmentally friendly bio-acidification solution for co-mitigating greenhouse gases and pollutants from livestock manure, a typical agricultural biowaste. Future research should focus on developing targeted strategies to suppress NH_3_ emissions during the thermophilic composting phase to further enhance the technology’s full-chain emission-reduction performance. In addition, strategies should be developed to enhance the biogas production after LAB SynCom acidification.

## CRediT authorship contribution statement

Jun Liu: Conceptualization, Methodology, Software, Funding acquisition, Writing-review & editing. Jing He: Methodology, Investigation, Data Curation, Funding acquisition, Writing-review & editing. Yanliang Xu, Bo Wu, Yifu Chen, Shuqi Zou, Yutian Wu, and Rongfeng Jiang: Investigation, Visualization, Data curation, Formal analysis, Validation. Mingxiong He: Conceptualization, Supervision, Review. Jinping Dai: Project administration, Funding acquisition, review & editing. Xia Li: Project administration, Funding acquisition, Conceptualization, Writing-review & editing.

## Data availability

16S rRNA gene amplicon sequencing data generated in this study have been deposited in the NCBI Sequence Read Archive (SRA) under accession number PRJNA1193855 and are publicly available.

## Acknowledgement

We thank Anne Kupczok and Dick de Ridder (Wageningen University & Research) for the valuable discussions on the research and comments on the manuscript.

